# Trophic niche overlap between endemic and invasive *Phelsuma* geckos identifies key plant resources for management

**DOI:** 10.64898/2026.12.03.771062

**Authors:** Grégory Deso, Giacomo Rosa, Jérémie Souchet, Jean-Michel Probst, Shiva Moutoucomarapoule, Léa Soler, Théo Neyhouser, Xavier Porcel, Malay Pandey, Nicolas Dubos

## Abstract

Competition for food is one of the main mechanisms through which invasive species impacts native ones. Subtle differences in diet may drive the partitioning of their niche and allow coexistence. The identification of key resources that are mostly used by native species, but less by invasive ones represents a promising avenue for habitat management to mitigating the invasion. We conducted an experimental design in semi-natural conditions aiming to identify the differences in food preferences between the endemic gecko, *Phelsuma inexpectata*, and the invasive *P. laticauda*. Among 56 plant taxa made available to geckos on tree trunks (34 exotic and 22 indigenous/endemic), we recorded the feeding behaviour of both gecko species and tested for differential preferences. We further quantified trophic niche overlap, and tested whether gecko species fed preferentially on native or exotic plants, and on flowers or fruits. We found evidence of a strong trophic niche overlap, and yet identified four plant taxa that were significantly more used by *P. inexpectata,* including two native plant taxa. The endemic species tended to prefer native plants over exotic ones, and fed more on flowers, while *P. laticauda* fed more on fruits. We recommend the consideration of the two native plant taxa for habitat restoration and highlight an undocumented mechanism of invasion for the study species, bringing evidence of competition for food. This experiment enabled us to identify key plant resources for habitat management, and could be applied to other systems at the benefit of both native flora and fauna, while mitigating the impact of invasive species.

## Introduction

Trophic niche overlap defined as the shared use of food resources by co-occurring species, can increase competition for limited resources and represents an important pathway through which invasive species may affect native biodiversity (Lamb et al., 2021; Gaia et al., 2026). These interactions are expected to be particularly important on oceanic islands, where arthropod scarcity often forces endemic species to expand their diet toward plant resources such as nectar and fruits, a phenomenon known as interaction release (Olesen and Valido, 2003; Valido and Olesen, 2019). Endemic island species often occupy relatively narrow ecological niches and are therefore especially vulnerable to invasive competitors. In contrast, invasive species typically exhibit broader ecological niches and greater behavioural plasticity, enabling them to exploit a wider range of food resources (Courant et al., 2017; Balzani et al., 2021; Dubos et al., 2025; Deso et al., 2026). These contrasting ecological strategies may increase trophic overlap and competition for critical non-prey resources.

Day geckos of the genus *Phelsuma* frequently specialize in specific food resources (Austin, Arnold, and Jones, 2004; Rocha et al., 2007) and have evolved phenotypic and behavioural traits to exploit of local floral resources (Hansen, Beer, and Mu, 2006). Beyond simply feeding on flowers, several *Phelsuma* species contribute to plant pollination through pollen transfer while feeding, thereby enhancing plant reproduction (Nyhagen et al., 2001; Hansen, 2005; Deso et al., 2008; Bègue et al., 2014; Tamon, Russeil, and Thomas, 2018). On Réunion Island, targeted surveys conducted over recent decades have substantially improved our understanding of plant use by the endemic *Phelsuma inexpectata*, highlighting that the species visits and uses native, endemic, and also exotic plant species (Bour, Probst, and Ribes, 1995; Probst, 2002; Hoarau et al., 2021; Porcel et al., 2021; Porcel, Luspot, and Probst, 2022). Since ecologists documented the introduction of *Phelsuma laticauda* to Réunion Island around 1975 (Moutou, 1995), its strong colonization capacity has raised growing concern regarding potential competition with the two endemic *Phelsuma* species (Hoarau et al., 2021; Deso et al., 2023b; Cadet and Pasco, 2025). *Phelsuma inexpectata* was accidentally introduced in a botanical garden (*Domaine du Café Grillé,* Saint-Pierre, south of the Island) around 2012 through the transportation of *Pandanus utilis*. Shortly after, *P. laticauda* also colonized the site around 2015. This sequence of introductions offers a unique opportunity to investigate trophic interactions after more than a decade of sympatry. Previous studies have documented differences in habitat use between the two species, suggesting that *P. inexpectata* preferentially persists within native vegetation, where a population exceeding one hundred individuals still persists despite years of sympatry with *P. laticauda* (Porcel et al., 2021). The mechanisms allowing this persistence remains unknown. Identifying food preferences and quantifying trophic niche overlap may provide key insights into the ecological impact of invasive species (Gallien and Carboni, 2017; Lamb et al., 2021). Experimental food selection approaches have been successfully applied to investigate dietary preferences and resource selection in reptiles, including snakes and geckos (Hansen, Beer, and Mu, 2006; Glaudas and Alexander, 2017; Lamb et al., 2021; Deso, Reynier, and Rato, 2024; Deso and Barrio, 2026). Such studies can directly guide conservation planning and habitat restoration programmes. In particular, identifying plant species preferentially exploited by native species, but only rarely used by invasive ones, can help establish restoration targets and mitigate potential trophic competition.

We conducted a study of a population of *P. inexpectata* in sympatry with *P. laticauda* to identify the plant species used most frequently by each gecko species for foraging. We quantified trophic niche overlap to identify candidate plant species for habitat restoration. As previous studies suggested that *P. inexpectata* tends to prefer native vegetation (Porcel et al., 2021; but see Hoarau et al., 2021), we expected a higher selection of native plant species. We further tested whether food selection is driven by origin status (native *versus* exotic), resource type (flowers *versus* fruits).

## Materials and Methods

### Study site

We conducted the study at *Domaine du Café Grillé*, a 14-ha botanical garden in Pierrefonds, municipality of Saint-Pierre, southern Réunion Island (21.307° S; 55.42207° E; Fig. 1). The garden hosts over 2,000 plant taxa, including indigenous, endemic and exotic species established over the past 30 years (J.-M. Luspot, pers. comm.).

**Figure 1.**
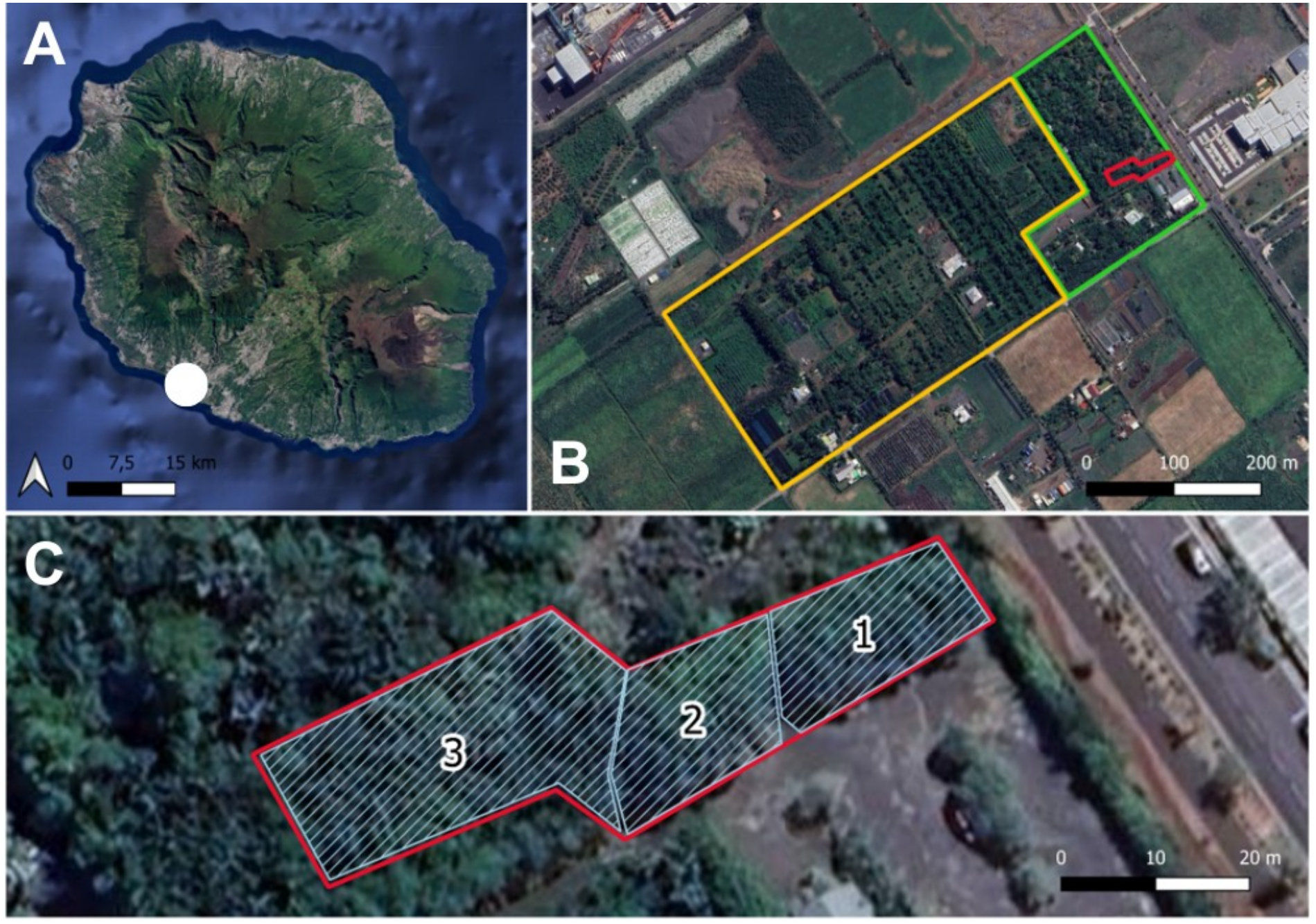
(A) Location of the study site (Domaine du Café Grillé, municipality of Saint-Pierre) on Réunion Island. (B) The green frame represents the public botanical garden and the red frame the study area, with a detailed view of the three native-plant patches The green frame the public botanical garden, and the red frame the study area with a zoom in the three patches of native plants (C).

Observers first recorded the endemic gecko *P. inexpectata* at the site in 2012, likely following an unintentional translocation *via* plant material or visitor vehicles (Deso, 2001). Staff recorded *Phelsuma laticauda* three years later, in 2015 (J.-M. Luspot, pers. obs.), which likely arrived through similar pathways.

### Experimental design

We implemented our experimental design in three juxtaposed patches of native vegetation (0.1 ha) between 5^th^ January and 10^th^ September 2025. Two patches were dominated by *Pandanus utilis*, which also harboured a few exotic and native plant species at the basis of the trees (Patches 1 and 2, Fig. 1C), whereas the third patch is composed of indigenous tree species (Patch 3, Fig. 1C). We equipped 30 tree trunks with experimental platforms randomly across the three patches. The platforms remained on the same trees throughout the study period. Each platform consisted of a small melamine board attached to the trunk using a wooden support stick. Each board contained four small receptacles (bottle caps), secured to the surface with a hook-and-loop fastening system (Fig. 2). We selected a panel of plants exclusively sourced from the botanical garden, including flowers and fruits of indigenous, endemic, and exotic plants, which were previously documented to be used by either species (Bour, Probst, and Ribes, 1995; Probst, 2002; Deso et al., 2008, 2026; Porcel et al., 2021; Porcel, Luspot, and Probst, 2022). We replaced all food items daily on site and placed them directly into the receptacles without any storage phase. We tested a total of 56 plant taxa, including 34 exotic taxa and 22 indigenous/endemic taxa (Table S1). We specified whether the tested food item was the flower or the fruit. We tested both flower and fruit for eight taxa, which results in 64 food items tested. For each plateform, the four food items comprised two exotic and two indigenous/endemic plant taxa.

**Figure 2.**
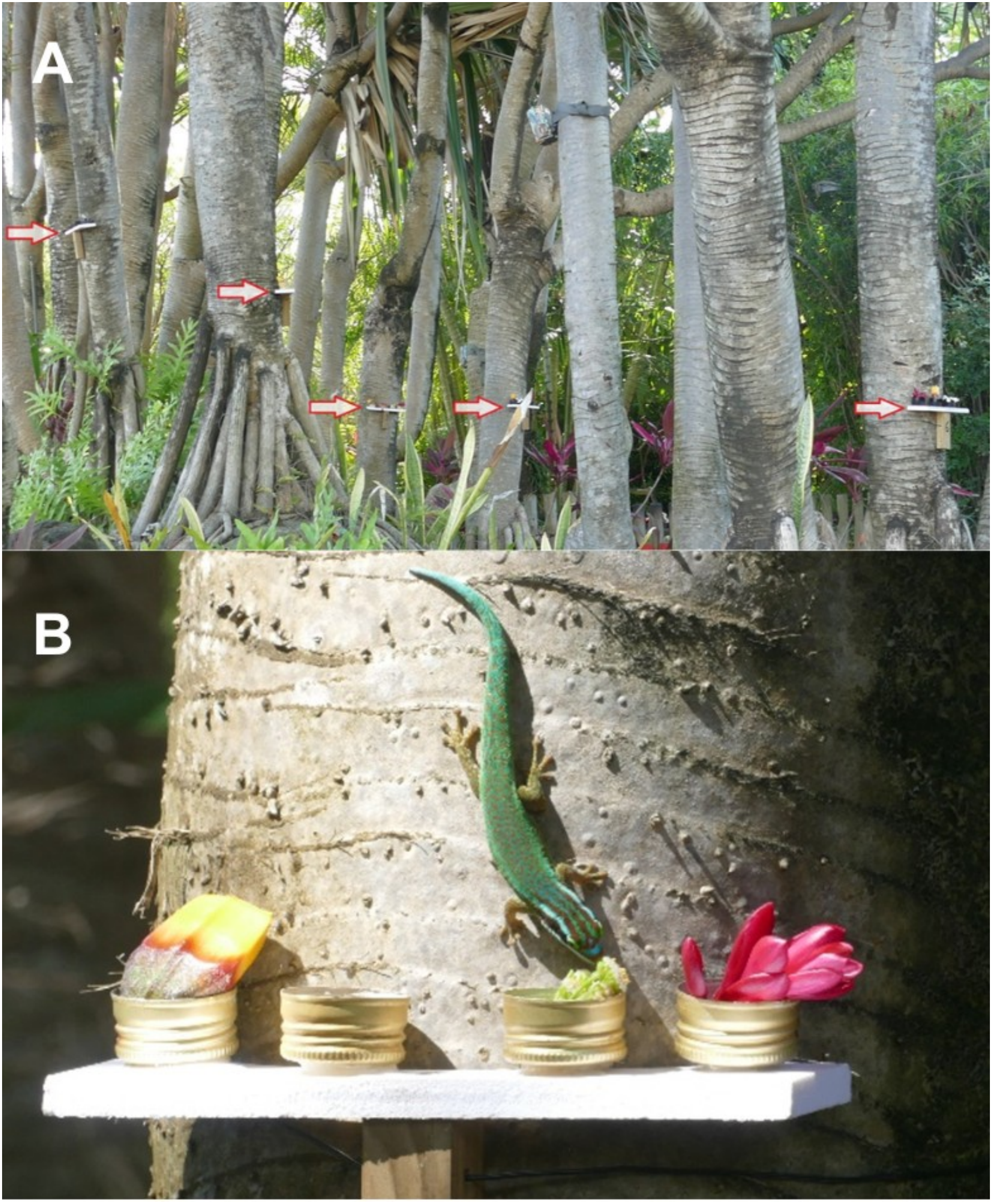
(A) Layout of the experimental platforms. Arrows indicate the location of the platforms on each tree. (B) Example of an experimental platform equipped with food resources, with a *Phelsuma inexpectata* individual feeding. Photos by G. Deso.

Throughout this study, a plant taxon refers to a plant species or sub-species, whereas a food item refers to a flower or a fruit presented to geckos during the experiments. When we tested both flowers and fruits of the same species, we considered them two distinct food items. We indicated the endemic status at the species level, or sub-species level when applicable. We could not test every combination of food items among the four receptacles per platform due to variable availability between seasons. Nonetheless, we attempted to maximize the number of different combinations every day by selecting different sets.

We grouped fruit colours into six categories (white, dark, yellow, orange, red, and green), whereas flowers were classified into five categories (white, yellow, pink, red, or violet).

We recorded all feeding events by both gecko species through direct behavioural observation conducted by a minimum of three observers simultaneously within the three study patches.

Observers continuously monitored the experimental platforms and recorded each feeding event as it occurred, following an all-occurrences sampling approach (Altmann, 1974; Lehner, 1992). Observation was performed with bare eye. We assumed that observer proximity did not affect the behaviour of gecko individuals, since both species are known to be particularly unaffected by approaching objects (Dubos et al., 2023b). Between 5th January and 22nd May, each survey day consisted of two sessions of three-hours in each patch, one in the morning (08:30–11:30) and one in the afternoon (13:30–16:30). From 23rd May 2025 on, following a seasonal decrease in gecko activity associated with the transition from austral summer to winter, we restricted monitoring to a single daily session of four hours conducted between 10:00 and 14:00. This enabled us to include the period of highest gecko activity corresponding to the warmest period of the day. For each platform visit, we noted the interaction type for each of the four item (classified as ‘consumed’,‘sniffed only’ or ‘no interaction’) with ‘consumed’ recorded only when ingestion or licking was directly observed and ‘sniffed only’ when a gecko investigated a food item without ingesting nor licking it. We also noted the following information: the four food items available on the platform (plant species, specifying fruit or flower), gecko species, gecko individual (identified via dorsal pattern recognition in the field or from photographs), date, observer, session start and end time, platform number, sex when identifiable, age class (adult or juvenile), presence of intra- or interspecific competitors, and photographic identifier. For *Pandanus utilis*, items classified as « fruit » corresponded to the consumption of the fleshy tissues surrounding the seeds. The seeds themselves were not consumed. For the purposes of this study, we defined a feeding event as the actual consumption of a food item because sniffing alone may not reliably reflect true food selection.

### Identifying differential plant preferences

We first identified which food item geckos consumed most frequently and tested for difference between the two species using a generalized linear mixed model (GLMM, binomial family, lme4 R package; Bates et al., 2015). We used food consumption (consumed vs. not consumed) as a binary response variable. We included food items as fixed effect, with 32 items with sufficient statistical power, corresponding to 31 plant taxa (only *Dictyosperma album* was represented by both flower and fruit; Table S2). We added a two-level gecko species effect (*P. inexpectata* vs. *P. laticauda*). We tested whether item selection differed between species using an interaction term between species and food item. To account for differences in the number of visits among platforms, we included platform ID as a random effect. We also controlled for individual preferences by including gecko ID as a random effect.

### Fruit versus flower

We determined food item type preference (fruit vs. flower) for each gecko using binomial GLMM. We used food consumption (consumed *vs*. not consumed) as the response variable and item type (fruit *vs*. flower) and gecko species as fixed effects. We included the same random effects as in the previous analysis. To determine whether the two species differed in their preference, we compared this additive model to an interactive model containing an interaction term between item type and gecko species. We evaluated models based on Information Theory using Akaike’s Information Criterion (AIC; Burnham and Anderson, 2002).

### Native versus exotic plant species

We tested whether the two gecko species selected preferentially exotic or native plant taxa with two approaches. We first tested whether the probability of selecting native or exotic plant taxon differed between species using binomial GLMM. The approach was similar to the aforementioned one, except we substituted item type with origin status (native *vs*. exotic). We assessed statistical support for differential preference by comparing additive and interactive models using AIC.

Second, we investigated the influence of plant origin status on the amount of feeding events separately for fruits and flowers, testing whether the amount of feeding events on native *versus* exotic plants differed between species using Poisson GLMM (log-link function). Because lizards can display preferences for specific food colours, which can be specific to fruits and flowers (e.g. Marshall, 2005; Hansen, Beer, and Mu, 2006), we also accounted for the potentially confounding effect of colour. We included gecko species, plant status (native versus exotic) as fixed effects. We added colour category as fixed effects (5 levels for flowers, 6 levels for fruits). We included individual identity as a random intercept to account for repeated observations of the same gecko. We based model selection on the AIC and Bayesian Information Criterion (BIC). We estimated marginal means using the package *emmeans* to visualize differences among colour categories and plant origin. Pattern visualizations were performed under Python. All quantitative analyses were conducted under R version 4.5.2 (R Core Team, 2025).

### Quantifying trophic niche overlap

We quantified trophic niche overlap by evaluating dietary diversity, trophic niche breadth, plant richness, diet dissimilarity and individual specialization. For each individual, we summed feeding events across all plant taxa. We quantified dietary diversity using the Shannon diversity index, estimated dietary breadth using Levins’ niche breadth index, and computed plant richness as the number of plant species consumed by each individual.

We tested whether dietary diversity, niche breadth, plant richness, total flower consumption, and total fruit consumption differed between species using Wilcoxon rank-sum tests. We also quantified trophic overlap using Pianka’s niche overlap index.

We compared diet composition between species using Bray–Curtis dissimilarities and permutational multivariate analysis of variance (PERMANOVA). We used non-metric multidimensional scaling (NMDS) to visualize dietary patterns, and identified which plant taxon contributed the most to dietary differentiation using SIMPER analyses.

### Individual specialization

To assess individual specialization, we recorded the number of feeding events per plant species for each individual, treating each gecko species separately. To control for sample bias, we discarded data with fewer than three and five feeding events per individual, creating two distinct datasets. We carried out these analyses following the Roughgarden approach (Roughgarden, 1976) and using the Psi index (Bolnick et al., 2002). The former considers the within-individual component (WIC), the between-individual component (BIC), and the total niche width of the population (TNW); the WIC/TNW ratio measures the individual trophic specialization at the population level (i.e., individual specialization proxy). The proportional similarity Psi index measures the similarity between the diet of an individual and that of the population.

## Results

We recorded a total of 1,102 behavioural observations during the feeding trials, comprising 773 observations of *Phelsuma inexpectata* and 329 of *P. laticauda*. Among these, 493 observations included at least one feeding event (168 for *P. inexpectata* and 325 for *P. laticauda*), yielding a total of 1,426 plant–gecko feeding interactions. When aggregating interactions at the individual level, 126 individual geckos fed on plant resources at least once. The median number of feeding interactions per individual was six for *P. inexpectata* and four for *P. laticauda*, with substantial inter-individual variation in both species.

### Differential plant preferences

The native *P. inexpectata* consumed significantly more items from *Galphimia glauca* flower, *Heliotropium foertherianum* flower, *Psiadia retusa* flower and *Dictyosperma album* flower than *P. laticauda* (Table S2). Conversely, *P. laticauda* consumed significantly more *Coccoloba uvifera* fruits and *Dictyosperma album* fruits than *P. inexpectata*. The consumption of other food items did not differ.

### Fruit versus flower

The two gecko species preferred different item type (the best model included the species interaction; ΔAIC = 22.89). *P. inexpectata* strongly preferred feeding on flowers over fruits, whereas *P. laticauda* showed a preference for fruits over flowers (Fig. 3; Table S3).

**Figure 3.**
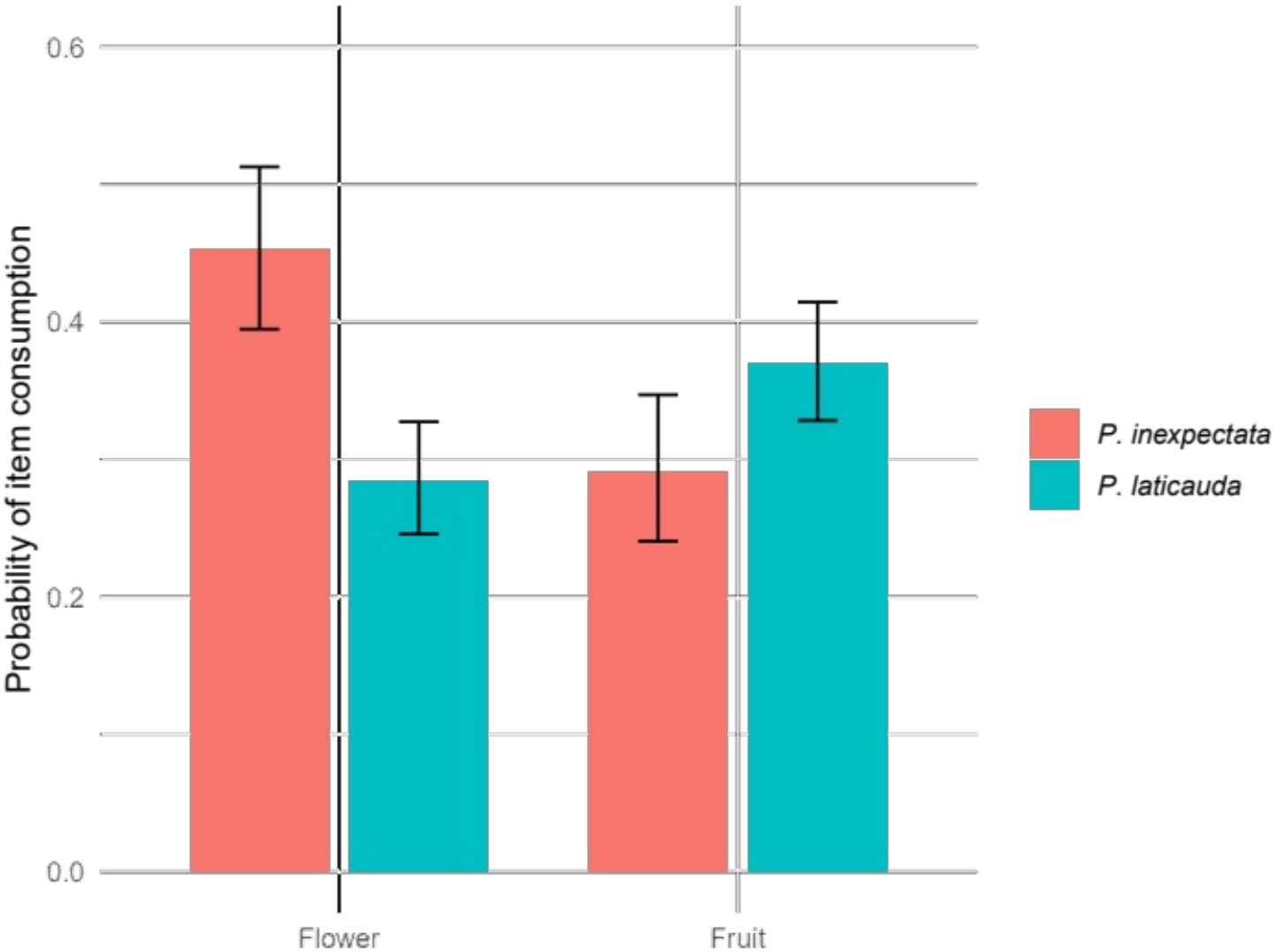
Predicted probability of selecting flowers or fruits by *Phelsuma inexpectata* (red) and *P. laticauda* (blue), estimated from the best-supported binomial GLMM. Error bars indicate standard errors.

Flower consumption differed significantly between gecko species, with *P. inexpectata* consuming flowers more frequently than *P. laticauda* (Wilcoxon test: *W* = 2297.5, *p* = 0.008; Fig. 3, S2). However, fruits were consumed in comparable frequency (Wilcoxon test: W = 1933, p = 0.442).

### Native versus exotic

We found weak statistical support for a difference in plant origin preference between the two species (ΔAIC = 1.50). Both species selected exotic plants more frequently than native ones, although *P. inexpectata* tended to select native plant more often than *P. laticauda* (Fig. 4; Table S4).

**Figure 4.**
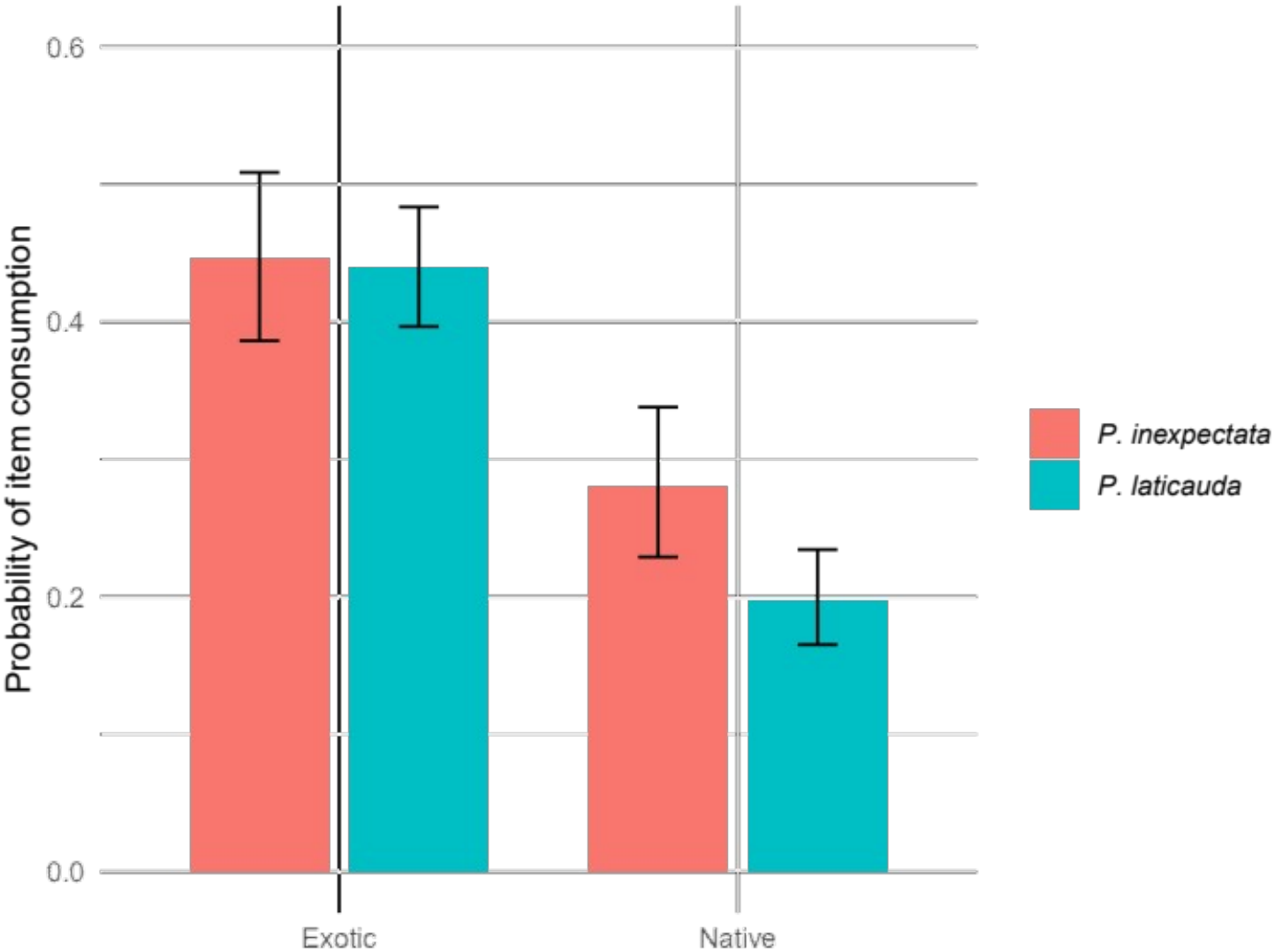
Predicted probability of selecting exotic or native plants by *Phelsuma inexpectata* (red) and *P. laticauda* (blue), estimated from binomial GLMM. Error bars indicate standard errors.

With the approach using Poisson GLMM performed individually for fruits and flowers, selection based on AIC and BIC supported simpler additive models over more complex models including species-by-status interactions, indicating limited evidence for species-specific responses to plant colour or origin (Table S5). No species effect was detected for flower consumption (β = -0.156 ± 0.094 SE, z = -1.66, p = 0.098; Table S6), and feeding events. Feeding rates did not differ between native and exotic flowers (β = 0.002 ± 0.144, z = 0.02, p = 0.986; Fig. 5). Flower colour influenced feeding events, with yellow flowers receiving more visits than white flowers (β = 0.369 ± 0.153, z = 2.41, p = 0.016). Pairwise comparisons further showed that yellow flowers were visited more frequently than both pink (p = 0.016) and red flowers (p = 0.006; Table S7).

**Figure 5.**
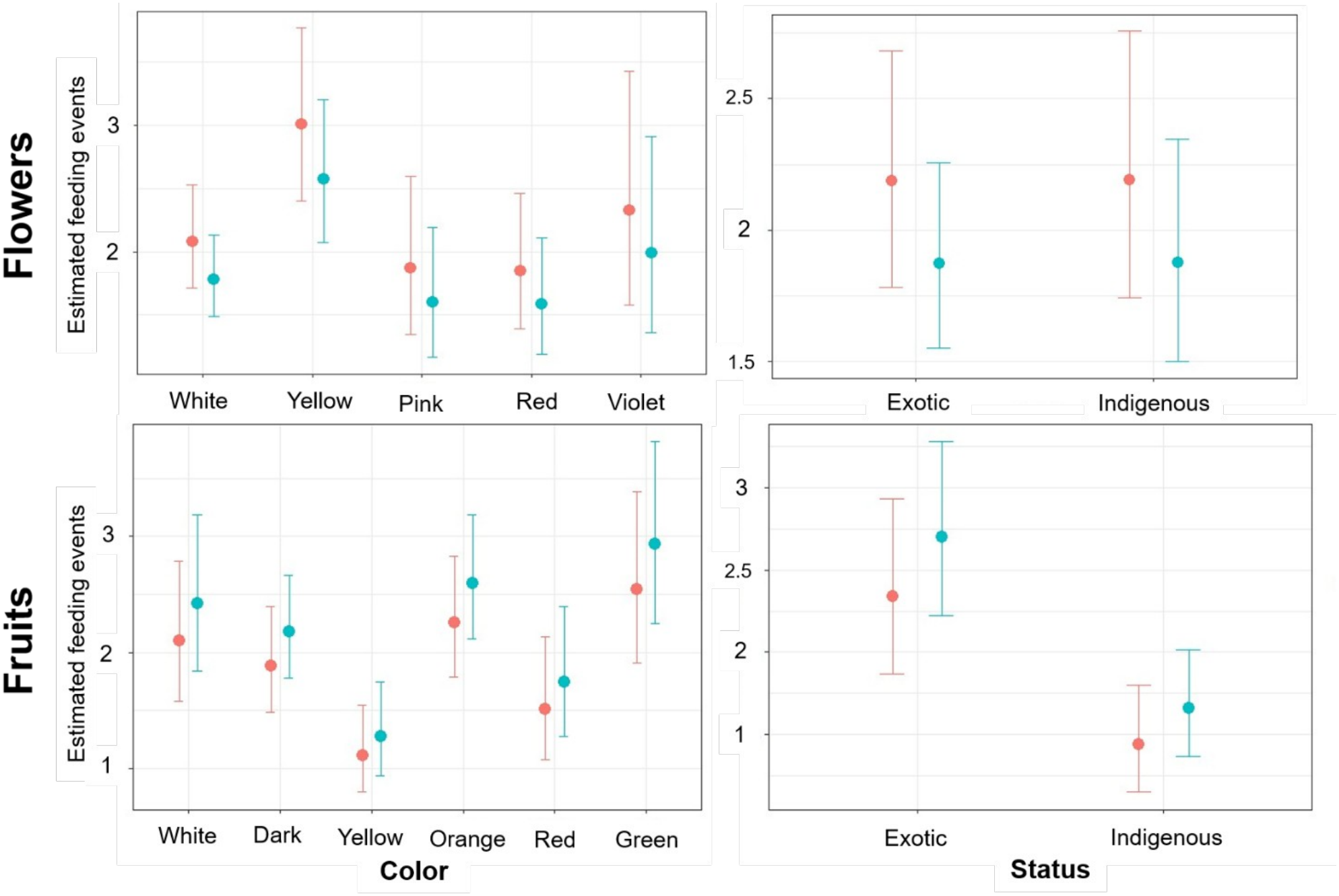
Estimated feeding events for the two species depending on food resource. Red corresponds to *P. inexpectata*, blue to *P. laticauda*.

Feeding events were significantly less frequent on native fruits than on exotic fruits (β = -0.488 ± 0.135, z = -3.61, p < 0.001; Figure 3). No overall difference between the two gecko species was detected (β = 0.141 ± 0.108, z = 1.30, p = 0.193). Fruit colour also affected feeding frequency, with yellow fruits receiving fewer feeding events than white fruits (β = -0.638 ± 0.215, z = -2.97, p = 0.003). Post-hoc comparisons indicated that yellow fruits were consumed less frequently than orange (p < 0.001), white (p = 0.036), and green fruits (p = 0.002; Table S7).

### Diet composition and trophic overlap

Diet diversity did not differ significantly between species. The Shannon diversity index was similar between species (Wilcoxon test: *W* = 2060, *p* = 0.154) and plant species richness per individual did not differ significantly (Wilcoxon test: *W* = 2077, *p* = 0.128). Levins’ niche breadth index also showed no significant difference between species (Wilcoxon test: *W* = 2063, *p* = 0.149). Multivariate analyses indicated weak differences in diet composition between the two species.

A PERMANOVA based on Bray–Curtis dissimilarity revealed a marginal effect of species on diet composition (R² = 0.012, F = 1.48, p = 0.088). Ordination using NMDS (Fig. S1) produced a two-dimensional solution with stress = 0.123, indicating a good representation of the data and a strong overlap between species, which was also confirmed by Pianka’s niche overlap index (0.84).

SIMPER analysis identified four main plant taxa contributing to dietary differences between gecko species (Table S1). Among flowers, *Psiadia retusa* (average dissimilarity = 0.084, p = 0.026) and *Dictyosperma album* (average dissimilarity = 0.012, p = 0.021), and among fruits, *Tournefortia arborescens* (average dissimilarity = 0.012, p = 0.013) and *Pandanus utilis* (fruit tissue) average dissimilarity = 0.001, p = 0.014), were the resources contributing the most strongly to interspecific differences. However, each taxon individually accounted for a relatively small proportion of the overall dissimilarity.

### Individual specialization

The results were generally consistent between the two datasets (Table S8). The WIC/TNW ratio was statistically significant, indicating moderate individual specialization (*P. inexpectata*: WIC/TNW=0.43, p= 0.001; *P. laticauda*: WIC/TNW=0.47, p= 0.001), whereas Psi showed no significant departure from null expectations (*P. inexpectata*: Psi =0.28, p= 1; *P. laticauda*: Psi = 0.30, p= 1). This indicated that individuals shared the same overall resources without structured individual specialization. Therefore, in this experimental context, both species appear to be generalists with flexible individual preferences rather than true specialists.

## Discussion

Our experiment revealed a high degree of trophic overlap between *P. inexpectata* and *P. laticauda*, while also successfully identifying consistent differences in the use of several key plant resources. Both species exhibited comparable dietary diversity, niche breadth, and plant species richness, with only weak differentiation in overall diet composition. The high trophic overlap may contribute to interspecific competition between the two species and represent one mechanism of the invasiveness of *P. laticauda* over *P. inexpectata*. Given the greater territoriality and higher demographic rates of *P. laticauda* (Deso et al., 2023a), alongside competition for space and the broader ecological tolerance of the invasive species (Dubos et al., 2022, 2023a), our results suggest that food competition may represent an additional threat contributing to the long-term decline of *P. inexpectata.* However, the fine-scale differences in resource exploitation may have contributed to the persistence of *P. inexpectata* for 10 years. The identified key plant resources may be exploited for habitat management and mitigate trophic overlap between the two species.

### Plant taxa preferences

A limited number of plant species (*Galphimia glauca, Heliotropium foertherianum, Psiadia retusa, Dictyosperma album, Tournefortia arborescens,* and *Pandanus utilis*) accounted for much of the dietary differentiation between the two geckos. Differential plant preferences may result from differing sensitivity to visual cues (see further details in the next subsection) and chemical composition of the item, which is consistent with previous results on *Phelsuma* spp. (preferences differed between *P. ornata* and *P. grandis*; Hansen, Beer, and Mu, 2006; Minnaar et al., 2013). This result may be used as a guideline for plants to be selected or avoided for management. In a view of preserving native ecosystems from Reunion Island, we recommend the use of the indigenous *Heliotropium foertherianum* and *Psiadia retusa* for habitat restoration.

### Fruit versus flower

The two geckos behaved as generalist nectarivores-frugivores, confirming that plant resources are extensively shared in areas of sympatry, as previously suggested by Hoarau et al. (2021). However we highlighted a clear preference for flowers in *P. inexpectata*, and a preference for fruits in *P. laticauda*. The greater consumption of fruits from exotic plant species by *P. laticauda* is likely linked to its invasion history, as the species initially established itself in highly anthropogenic environments associated with human activities (Dubos et al., 2014, 2023a), where ornamental exotic vegetation predominates, before progressively expanding into more natural habitats (Claudin et al., 2022). This is consistent with recent observations showing that *P. laticauda* progressively incorporates native and endemic plant species into its ecological niche through remarkable behavioural plasticity (Deso et al., 2026). It also aligns with macroecological models highlighting the high invasive potential of this species in tropical island ecosystems (Dubos et al., 2023a). Over time, this high ecological flexibility could progressively weaken the mechanisms of ecological differentiation currently observed between the two species. Alternatively, should competitive interactions intensify, they could also promote increased ecological specialization and habitat partitioning, as has been observed in native reptiles of other regions (Williams, Horrocks, and Pernetta, 2020).

Our results also show that intrinsic plant characteristics can influence food selection for both geckos. Yellow flowers were visited significantly more frequently than white, red, or pink flowers, whereas yellow fruits were consumed less frequently than orange, green, or white fruits. These shared preferences suggest that visual cues play an important role in resource detection and selection, as previously proposed for other *Phelsuma* species involved in plant–pollinator interactions (Marshall, 2005; Hansen, Beer, and Mu, 2006; Minnaar et al., 2013).

### Native versus exotic

The endemic *P. inexpectata* tended to rely more on native plant species compared to *P. laticauda*. Although these differences involved only a two of the 32 food items tested (i.e. plants preferred by *P. inexpectata* and native to Réunion), they may play an important role in reducing interspecific competition between the two species, which should be assessed for future studies. This is consistent with previous studies showing that *P. inexpectata* is mainly associated with native vegetation, whereas *P. laticauda* preferentially colonizes patches of exotic vegetation (Porcel et al., 2021). A similar pattern has also been reported in other tropical reptiles, such as the endemic Barbados leaf-toed gecko *Phyllodactylus pulcher*, which is associated with native vegetation in contrast to the invasive *Hemidactylus mabouia* (Williams, Horrocks, and Pernetta, 2020).

### Limitations

Our two focal species feed not only on plant resources but also on animal prey (Dubos, Deso, and Probst, 2020; Baxter-Gilbert et al., 2021), including native invertebrates (Soler et al., 2025), as well as on other lizards (saurophagy; Clion et al., 2026) and occasionally on conspecifics (cannibalism; Bonnano and Sanchez, 2022). Our study provides only a partial characterization of their trophic niche. A more comprehensive assessment of the trophic niche of the critically endangered *P. inexpectata* will require extensive *in situ* observations.

Another important consideration concerns resource seasonality. Ideally, testing for food preference should imply to test all plant combinations in a standardized fashion. However, the availability of fruits and flowers, as well as their consumption by native and invasive species, varies over time (Zhang et al., 2024). This was the main cause of our imbalance design. Obtaining fresh food items with standardized effort may be challenging due to seasonality. However, the implementation of year-round sampling campaigns should enable us to obtain a more comprehensive understanding of seasonal trophic dynamics.

Our experimental design also necessarily simplified natural foraging conditions by presenting several food resources simultaneously on man-made platforms. Although this approach allowed us to compare food choices under comparable conditions, it did not reproduce the spatial distribution and microhabitat characteristics of resources encountered naturally. Future studies combining standardized food-choice experiments with observations of resource use under natural conditions could help determine how these factors influence trophic preferences. Consequently, because our study was conducted in a botanical garden characterised by exceptionally high plant diversity and resource availability, these findings should be extrapolated cautiously to more resource-limited habitats, where competitive interactions may be stronger.

Although most of our recorded feeding events occurred in absence of a direct competitor, competition—or its lack—can drive diet variation (Pinho et al., 2025). Future studies may focus on allopatric sites to detect potential shifts in trophic niche. However, such matter departs from our objectives, which is to provide guidelines for habitat restoration while mitigating the impact of the invasive species.

### Understanding the mechanisms of invasion and putative co-existence

Together with differences in habitat use, spatial and temporal partitioning within *Pandanus utilis* (Unpulished thesis), and avoidance behaviours observed during direct encounters between the two species (Deso et al., 2023), our results suggest that the persistence of *P. inexpectata*, and their putative coexistence of these two geckos does not rely on a single mechanism. Instead, our study adds a trophic component to this framework, highlighting the role of key plant resources and suggesting that the persistence of *P. inexpectata* likely depends on the combination of several complementary mechanisms. One factor that explains the coexistence between two co-occurring species is the trade-offs between foraging efficiency and competitive dominance (Kotler, Brown, and Subach, 1993; Ziv et al., 1993). The smaller species is supposedly the most efficient forager (which represents its competitive advantage) while the larger one is dominant and relies on aggressiveness and is thus able to exclude the smaller species when resources are rich (Kotler, Brown, and Subach, 1993; Ziv et al., 1993). Similarly, in our case, despite the high similarity in trophic niche, it may nevertheless be true that the two gecko species have differences in ability to harvest resources (such as nectar or pulp from food items) that are related to size and energetic differences. This possibility can be explored in future studies.

The example of an introduced population at Le Tampon in Réunion Island shows that a population can persist for several decades (approximately 25 years; Deso, 2001) before undergoing a marked decline. This decline was concomitant with the progressive degradation of its habitat, which became predominantly anthropogenic, characterized by increasingly simplified and less vegetated gardens. In this context, the arrival of *P. laticauda* probably represents an additional pressure acting alongside habitat degradation (Probst, Calimoutouonien, and Deso, 2019). This case suggests that although *P. inexpectata* can persist in urbanized landscapes and anthropogenic gardens, this capacity is insufficient when habitats are degraded and heavily colonized by *P. laticauda*.

### Implications for management

The conservation of the species cannot rely solely on maintaining vegetation cover or anthropogenic green spaces, but requires the preservation or restoration of functional native habitats capable of sustaining the quality of trophic, spatial, and behavioural interactions that appear to promote its coexistence with the invasive species. Ecological restoration should aim not only to recreate suitable habitats but also to restore the fine-scale ecological interactions that characterize them. More broadly, considering the functional availability and use of food resources the foodscape (Searle, Hobbs, and Gordon, 2007) may provide a useful perspective for habitat restoration. Maintaining or restoring populations of plant species such as *Galphimia glauca*, *Heliotropium foertherianum*, *Psiadia retusa*, *Pandanus utilis*, and *Tournefortia arborescens*, which were preferentially exploited by *P. inexpectata*, could help reinforce these natural mechanisms of ecological differentiation and thereby improve population resilience in the face of *P. laticauda* expansion.

The preference for flowers in the native species and fruits for the invasive one implies that potential conservation programmes involving food supplementation *in situ* should avoid fruits. This results also has implication for the public and the choice of ornamental plants. We recommend the development of public awareness campaigns aiming to discourage the use of fruit plantation throughout the distribution range of *P. inexpectata*.

In a context where climate change and the remarkable ecological plasticity of *P. laticauda* (Dubos et al., 2023a; Deso et al., 2026) are likely to further increase pressure on native populations, targeted restoration of habitats and their key plant resources appears to be a particularly promising conservation strategy for strengthening the resilience of *P. inexpectata*. More broadly, our results suggest that the conservation of threatened island reptiles depends not only on preserving their habitats but also on maintaining the functional ecological interactions that link them to their native plant communities. Integrating these interactions into restoration programs could provide an essential means of strengthening the resilience of endemic species in the face of biological invasions.

### Conclusions

This study demonstrates a high degree of trophic niche overlap between an endemic and an invasive gecko, while revealing subtle differences in food preferences. In addition to providing evidence for an additional mechanism of invasion (i.e. competition for food), the subtle trophic differences provide a practical basis for habitat restoration by identifying plant species that may preferentially benefit *P. inexpectata*. The ability of *P. laticauda* to exploit both exotic and native food resources highlights its ecological flexibility, whereas the persistence of *P. inexpectata* despite this overlap suggests that resource-rich habitats may facilitate long-term coexistence. Enhancing the availability of these key resources may help support the persistence of the endemic gecko while reinforcing native plant communities. Restoration actions may simultaneously preserve ecological interactions between endemic geckos and native plant communities, thereby reinforcing ecosystem resilience. We encourage the development of in situ food-preference experiments in other insular and continental systems to assess the generality of these patterns and their conservation relevance. More broadly, our study highlights the importance of integrating trophic interactions into habitat restoration programmes to improve the long-term conservation of endemic species facing biological invasions.

## Acknowledgments

We thank Unis-Cité for their support. We are deeply grateful to Jean-Michel and William Luspot, and all the staff of the botanical garden Domaine du Café Grillé for allowing us to perform our experiment and showing a warming will to preserve the nature of Réunion Island.

## Author contributions

GD proposed the experimental food-resource approach and led the first draft of the manuscript. ND, JS, and GD contributed to the study design and logistics. JMP, SM, LS, and TN collected the data. XP provided historical data. ND and GR performed the statistical analyses. All authors critically revised the manuscript and approved the final version.

## Declarations

The authors declare no conflict of interest.

## References

Altmann, J. (1974): Observational Study of Behavior : Sampling Methods. Behaviour 49: 227–267.

Austin, J.J., Arnold, E.N., Jones, C.G. (2004): Reconstructing an island radiation using ancient and recent DNA : the extinct and living day geckos ( Phelsuma ) of the Mascarene islands. 31: 109–122.

Balzani, P., Vizzini, S., Frizzi, F., Masoni, A., Lessard, J., Bernasconi, C., Francoeur, A., Ibarra-isassi, J., Brassard, F., Cherix, D., Santini, G. (2021): Plasticity in the trophic niche of an invasive ant explains establishment success and long-term coexistence. 691–696.

Bates, D., Mächler, M., Bolker, B., Walker, S. (2015): Fitting linear mixed-effects models using lme4. J. Stat. Softw. 67: 1–51.

Baxter-Gilbert, J., Baider, C., Florens, F.B.V., Hawlitschek, O., Mohan, A. V., Mohanty, N.P., Wagener, C., Webster, K.C., Riley, J.L. (2021): Nocturnal foraging and activity by diurnal lizards: Six species of day geckos (Phelsuma spp.) using the night-light niche. Austral Ecol. 46: 501–506.

Bègue, J., Sanchez, M., Micheneau, C., Fournel, J. (2014): New record of day geckos feeding on orchid nectar in Reunion Island : can lizards pollinate orchid species ? 7: 689–692.

Bolnick, D.I., Yang, L.H., Fordyce, J.A., Davis, J.M., Svanbäckn, R. (2002): Measuring individual-level resource specialization. Ecology 81: 2936–2941.

Bonnano, A., Sanchez, M. (2022): Phelsuma inexpectata. Herpetol. Rev. 53: 683.

Bour, R., Probst, J., Ribes, S. (1995): Phelsuma inexpectata Mertens, 1966, le lézard vert de Manapany-les-Bains (La Réunion): données chorologiques et écologiques (Reptilia, Gekkonidae). Dumerilia **2**: 99–124.

Burnham, K.P., Anderson, D.R. (2002): Model selection and multimodel inference: a practical information-theoretic approach. New York.

Cadet, V., Pasco, R. (2025): Evidence of sympatry between the endangered Réunion Island day gecko Phelsuma borbonica and the introduced gold dust day gecko Phelsuma laticauda on Réunion Island. Herpetol. Bull. 40–41.

Claudin, J., Porcel, X., Evain, C., Fastre, L., Lourdais, A. (2022): Distribution géographique : une population florissante de Gecko de Bourbon Phelsuma borbonica Mertens , 1966 dans une propriété privée de La Montagne ( Île de La Réunion ). 27–33.

Clion, L., Dubos, N., Souchet, J., Probst, J., Deso, G. (2026): Prédation d’un gecko nocturne par le Gecko vert de Manapany Phelsuma inexpectata. Bull. Phaethon 63: 41–43.

Courant, J., Vogt, S., Marques, R., Measey, J., Secondi, J., Rebelo, R., Villiers, A. De, Ihlow, F., Busschere, C. De, Backeljau, T., Rödder, D., Herrel, A. (2017): Are invasive populations characterized by a broader diet than native populations ? 1–16.

Deso, G. (2001): Note sur le transport insolite de Geckos verts, le cas du Phelsuma inexpectata. Bull. Phaethon 13: 56.

Deso, G., Barrio, G. (2026): Postprandial refuge selection strategy in the Montpellier Snake , Malpolon monspessulanus ( Hermann , 1804 ), in a human-altered landscape. Herpetol. Notes 61–64.

Deso, G., Dubos, N., Probst, J., Moutoucomorapoule, S., Neyhouser, T., Soler, L., Souchet, J. (2026): Behavioural plasticity and use of indigenous flora by the invasive Gold Dust Day Gecko , Phelsuma laticauda ( Boettger , 1880 ), on Réunion Island. Herpetol. Notes **19**: 465–469.

Deso, G., Probst, J.M., Sanchez, M., Ineich, I. (2008): Mertens , 1942 (Squamata : Gekkonidae) : deux geckos potentiellement pollinisateurs de l ’ île de La Réunion. Bull. La Société Herpétologique Fr. **126**: 9–23.

Deso, G., Reynier, T., Rato, C. (2024): Unsuspected pollinator potential? First DNA dietary analysis in Euleptes europaea (Gené, 1839) and confirmation of an omnivorous diet using video surveillance. Amphib. Reptil. **45**: 455–463.

Deso, G., Roesch, M.A., Porcel, X., Claudin, J., Probst, J., Luspot, J.-M., Dubos, N. (2023a): Interactions between the endemic gecko Phelsuma inexpectata and the introduced Phelsuma laticauda: understanding the drivers of invasion on Reunion island. Herpetol. Bull.

Deso, G., Roesch, M.A., Porcel, X., Claudin, J., Probst, J., Luspot, J., Dubos, N. (2023b): Interactions between the endemic gecko Phelsuma inexpectata and the introduced Phelsuma laticauda: understanding the drivers of invasion on Reunion island. Herpetol. Bull. 165: 21–23.

Dubos, N., Calesse, S., Webster, K.C., Bernet, C., Deso, G., Fieldsend, T.W., Maoulida, S., Mounir, S., Porcel, X., Probst, J.M., Saidou, H., Souchet, J., Thani Ibouroi, M., Roesch, M.A. (2025): Diverging effects of global change on future invasion risks of Agama picticauda between invaded regions: Same problem, different solutions. Sci. Total Environ. 1008: 180957.

Dubos, N., Deso, G., Probst, J.-M. (2020): Nocturnal foraging activity of the gold dust day gecko Phelsuma laticauda in Reunion and Mayotte. Données Nat. Anim. 26: 47.

Dubos, N., Fieldsend, T.W., Roesch, M.A., Stephane, A., Aurélien, B., Arthur, C., Ineich, I., Kenneth, K., Boris, L., Malone, S.L., Probst, J., Raxworthy, C.J., Crottini, A. (2023a): Choice of climate data influences predictions of current and future global invasion risks for two Phelsuma geckos. Biol. Invasions 25: 2929– 2948.

Dubos, N., Montfort, F., Grinand, C., Nourtier, M., Deso, G., Probst, J.-M., Razafimanahaka, J.H., Andriantsimanarilafy, R.R., Rakotondrasoa, E.F., Razafindraibe, P., Jenkins, R., Crottini, A. (2022): Are narrow-ranging species doomed to extinction? Projected dramatic decline in future climate suitability of two highly threatened species. Perspect. Ecol. Conserv. 20: 18–28.

Dubos, N., Piludu, N., Andriantsimanarilafy, R.R., Randrianantoandro, J.C., Andreone, F. (2014): New findings of Phelsuma grandis and P. laticauda (Sauria : Gekkonidae) at the southern edge of the range of the endangered Phelsuma serraticauda in eastern Madagascar. Herpetol. Notes 7: 21–23.

Dubos, N., Porcel, X., Roesch, M.A., Claudin, J., Pinel, R., Probst, J.M., Deso, G. (2023b): A bird’s-eye view: Evaluating drone imagery for the detection and monitoring of endangered and invasive day geckos. Biotropica 55: 911–919.

Gaia, R., Carolina, A., Camargo, P.R.S., Cunha, R., Fagner, B., Victor, D.S. (2026): Trophic Redundancy and the Hidden Dietary Overlap Between Native and Invasive Stream Fishes.

Gallien, L., Carboni, M. (2017): The community ecology of invasive species: where are we and what’s next? Ecography (Cop.). 40: 335–352.

Glaudas, X., Alexander, G.J. (2017): Food supplementation affects the foraging ecology of a low-energy, ambush-foraging snake. Behav. Ecol. Sociobiol. 71:.

Hansen, D.M. (2005): Pollination of the Enigmatic Mauritian Endemic Roussea Simplex ( Rousseaceae ): Birds or Geckos ? Ecotropica 11: 69–72.

Hansen, D.M., Beer, K., Mu, C.B. (2006): Mauritian coloured nectar no longer a mystery : a visual signal for lizard pollinators. Biol. Lett. 165–168.

Hoarau, G., Crestey, N., Porcel, X., Luspot, W., Deso, G., Dubos, N., Probst, J.-M. (2021): Interactions alimentaires du Gecko vert poussière d’or Phelsuma laticauda (Boettger, 1880) et du Gecko vert de Manapany Phelsuma inexpectata Mertens 1966 sur des fleurs exotiques (Île de La Réunion). Bull. Phaethon **53**: 89–91.

Kotler, B.P., Brown, J.S., Subach, A. (1993): Mechanisms of Species Coexistence of Optimal Foragers : Temporal Partitioning by Two Species of Sand Dune Gerbils. Oikos 67: 548–556.

Lamb, A.D., Watkins-, C.A.L.G.J., Jones, A., Warren, D.L., Iglesias, T.L., Brandley, M.C., Dornburg, A. (2021): Comparing the dietary niche overlap and ecomorphological differences between invasive Hemidactylus mabouia geckos and a native gecko competitor. Ecol. Evol. 11: 18719–18732.

Lehner, P.N. (1992): Sampling methods in behavior research. Poult. Sci. 71: 643 –649.

Marshall, J.E. (2005): The role of colour and odour in fruit selection by diurnal, endemic skinks (Oligosoma) in Aotearoa / New Zealand.

Minnaar, I.A., Köhler, A., Purchase, C., Nicolson, S.W. (2013): Coloured and Toxic Nectar: Feeding Choices of the Madagascar Giant Day Gecko, Phelsuma grandis. Ethology 119: 417–426.

Moutou, F. (1995): Phelsuma laticauda, nouvelle espèce de lézard récemment introduite à La Réunion. Bull. Phaethon 1: 33–34.

Nyhagen, D.F., Kragelund, C., Olesen, J.M., Jones, C.G. (2001): Insular interactions between lizards and flowers: Flower visitation by an endemic Mauritian gecko. J. Trop. Ecol. 17: 755–761.

Olesen, J.M., Valido, A. (2003): Lizards as pollinators and seed dispersers : an island phenomenon. 18: 177–181.

Pinho, C.J., Santos, B., Mata, V.A., Lopes, R.J., Romeiras, M.M., Lopes, E.P., Alves, P.C., Emerson, B.C., Vasconcelos, R. (2025): Table for two : Diet composition differences of allopatric and sympatric populations of island geckos. Glob. Ecol. Conserv. 57: e03412.

Porcel, X., Deso, G., Probst, J., Dubos, N. (2021): Sympatrie entre le Gecko vert de Manapany Phelsuma inexpectata endémique de la Réunion et le Gecko vert poussière d ’ or P . laticauda introduits au Domaine du café grillé : peuvent-ils cohabiter ? Bull. Phaethon 53: 36–38.

Porcel, X., Luspot, W., Probst, J.-M. (2022): Nectarivorie : le Gecko de Manapany Phelsuma inexpectata Mertens , 1966 et le Gecko vert poussière d ’ or Phelsuma laticauda (Boettger , 1880) sur les hampes florales du Palmier de Mac Arthur Ptychosperma macarthurii (H. Wendl. ex H.J. Veitch) H. Wendl. e. Données Nat. Anim. **28**: 47–49.

Probst, J.-M. (2002): Lézard vert de Manapany, Phelsuma inexpectata (Mertens, 1966). In: Faune Indigène Protégée de l’île de La Réunion, p. 93–95. Editions Nature & Patrimoine, Ed.

Probst, J., Calimoutouonien, M., Deso, G. (2019): Une nouvelle menace pour la population isolée et en déclin du Gecko vert de Manapany Phelsuma inexpectata Mertens, 1966 au Tampon : le Gecko vert poussière d’or Phelsuma laticauda (Boettger , 1880) (Île de La Réunion). Bull. PhaethonPhaethon **50**: 144–145.

R Core Team (2025): R: A language and environment for statistical computing. R Foundation for Statistical Computing.

Rocha, S., Posada, D., Carretero, M.A., Harris, D.J. (2007): Phylogenetic affinities of Comoroan and East African day geckos (genus Phelsuma): Multiple natural colonisations, introductions and island radiations. Mol. Phylogenet. Evol. 43: 685–692.

Roughgarden, J. (1976): No TitleResource partitioning among competing species-a coevolutionary approach. Theorerical Popul. Biol. 9: 388–424.

Searle, K.R., Hobbs, N.T., Gordon, I.J. (2007): It’s the “foodscape”, not the landscape: using foraging behavior to make functional assessments of landscape condition. Isr. J. Ecol. Evol. 53: 297–316.

Soler, L., Neyhouser, T., Moutoucomarapoule, S., Huet, N., Souchet, J., Dubos, N., Deso, G., Probst, J.-M. (2025): Prédation d’une Blatte cendrée Nauphoeta cinerea par le Gecko vert poussière d’or Phelsuma laticauda (Île de La Réunion). Bull. Phaethon 61: 53–55.

Tamon, J.-M., Russeil, V., Thomas, H. (2018): Observations de trois pollinisateurs endémiques et d’un pollinisateur indigène sur les fleurs de

Hibiscus boryanus DC. sur l’île de La Réunion (Passeriformes : Zosteropidae ; Squamata : Gekkonidae ; Hymenoptera : Apidae). Cah. Sci. l’Océan Indien Occident. **9**: 11–14.

Valido, A., Olesen, J.M. (2019): Frugivory and Seed Dispersal by Lizards : A Global Review. 7:.

Williams, R.J., Horrocks, J.A., Pernetta, A.P. (2020): Habitat use by an endemic and a non-native gecko: natural habitat provides a last refuge for the Barbados Leaf-Toed gecko. Neotrop. Biodivers. 6: 127–137.

Zhang, Y., Li, J., Li, Y., Tarkan, A.S., Andreou, D., Britton, J.R. (2024): Trophic niche variation and niche overlap between invasive mrigal carp and native mud carp in southern China. Biol. Invasions 26: 1521–1534.

Ziv, Y., Abramsky, Z., Kotler, B.P., Subach, A. (1993): Interference Competition and Temporal and Habitat Partitioning in Two Gerbil Species. Oikos 66: 237– 246.

