## Supporting information for "Trophic niche overlap between endemic and invasive *Phelsuma* geckos identifies key plant resources for management"


Deso et al.


### Supporting information

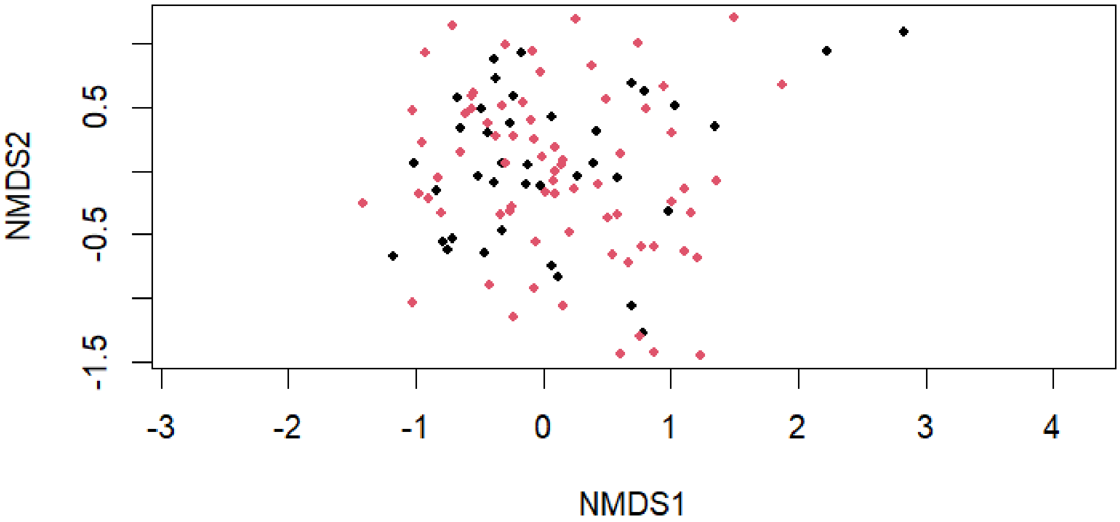


**Figure S1** Non-metric multidimensional ordination plot based on Bray-Curtis dissimilarities. Pink diamonds represent *P.inexpectata* and black diamonds represent the *P.laticauda*.

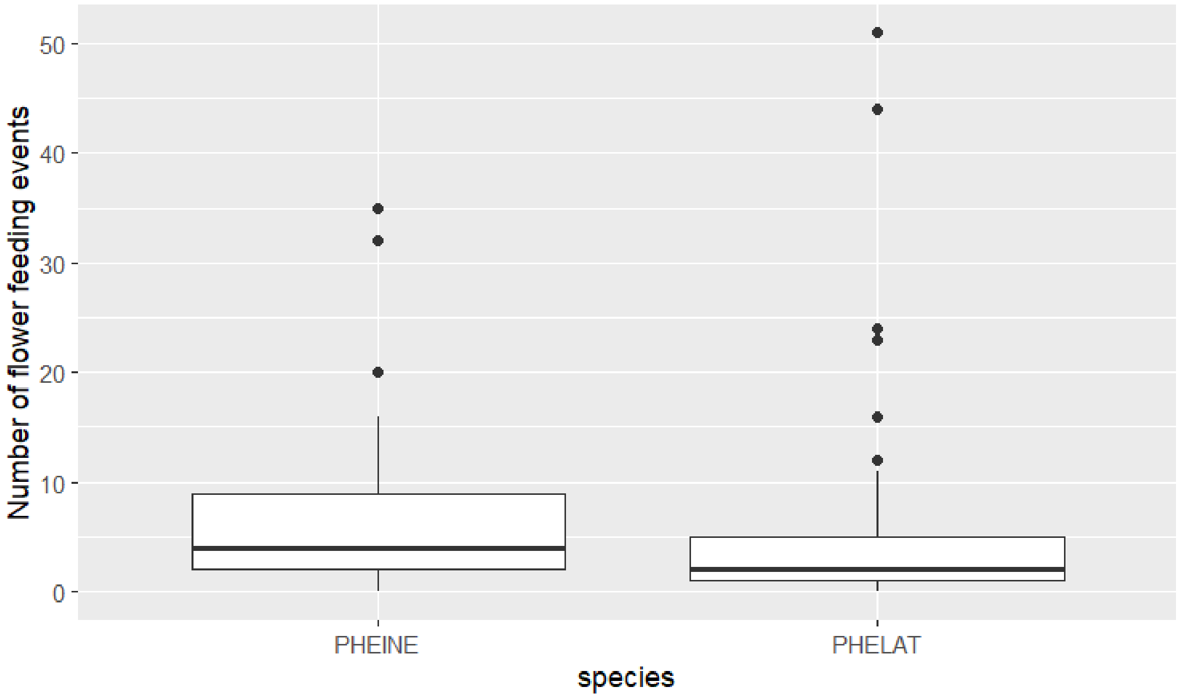


**Figure S2** Boxplot representing the number of flower feeding events for the two species. Bold lines represent median, boxes correspond to interquartile ranges, whiskers include minimum and maximum values and points are outliers.

**Table S1** Results of SIMPER analysis. Average: species contribution to average between-group dissimilarity; SD: average to standard deviation ratio; Pheine and Phelat: average abundances per species; cumsum: ordered cumulative contribution.

| Species | Food type | Average | SD | Ratio | Pheine | Phelat | cumsum | p |
|---|---|---|---|---|---|---|---|---|
| *Galphimia glauca* | Flower | 0.08 | 0.10 | 0.81 | 1.33 | 0.84 | 0.09 | 0.145 |
| *Psiadia retusa* | Flower | 0.08 | 0.10 | 0.83 | 1.37 | 0.72 | 0.19 | **0.026** |
| *Xanthostemon chrysanthus* | Flower | 0.06 | 0.10 | 0.57 | 1.00 | 0.63 | 0.25 | 0.257 |
| *Spondias purpurea* | Fruit | 0.05 | 0.10 | 0.50 | 0.40 | 1.01 | 0.31 | 0.998 |
| *Carica papaya* | Fruit | 0.05 | 0.09 | 0.55 | 0.67 | 0.65 | 0.36 | 0.497 |
| *Mangifera indica* | Fruit | 0.04 | 0.08 | 0.48 | 0.44 | 0.80 | 0.41 | 0.693 |
| *Dictyosperma album* | Fruit | 0.04 | 0.08 | 0.46 | 0.35 | 0.41 | 0.45 | 0.98 |
| *Dracaena floribunda* | Fruit | 0.04 | 0.10 | 0.38 | 0.47 | 0.16 | 0.49 | 0.05 |
| *Pandanus sylvestris* | Fruit | 0.04 | 0.07 | 0.53 | 0.37 | 0.59 | 0.53 | 0.851 |
| *Plumeria rubra* | Flower | 0.04 | 0.09 | 0.41 | 0.28 | 0.45 | 0.57 | 0.18 |
| *Ixora chinensis* | Flower | 0.03 | 0.07 | 0.45 | 0.37 | 0.24 | 0.61 | 0.05 |
| *Scaevola taccada* | Fruit | 0.03 | 0.06 | 0.53 | 0.37 | 0.35 | 0.64 | 0.117 |
| *Citrus x limon* | Fruit | 0.03 | 0.06 | 0.50 | 0.40 | 0.31 | 0.67 | 0.834 |
| *Begonia salaziensis* | Flower | 0.03 | 0.07 | 0.40 | 0.42 | 0.19 | 0.70 | 0.135 |
| *Musa acuminata Colla* | Fruit | 0.03 | 0.07 | 0.35 | 0.53 | 0.17 | 0.73 | 0.28 |
| *Alpinia purpurata* | Flower | 0.02 | 0.06 | 0.41 | 0.23 | 0.40 | 0.76 | 0.992 |
| *Coccoloba uvifera.* | Fruit | 0.02 | 0.06 | 0.42 | 0.12 | 0.70 | 0.78 | 1.000 |
| *Heliotropium foertherianum* | Flower | 0.02 | 0.06 | 0.43 | 0.35 | 0.34 | 0.81 | 0.666 |
| *Pyrostria commersonii* | Flower | 0.02 | 0.05 | 0.43 | 0.30 | 0.27 | 0.84 | 0.441 |
| *Cuphea ignea* | Flower | 0.02 | 0.08 | 0.24 | 0.16 | 0.19 | 0.86 | 0.306 |
| *Ipomoea pes-caprae* | Flower | 0.02 | 0.05 | 0.43 | 0.47 | 0.20 | 0.88 | 0.155 |
| *Psidium cattleyanum* | Fruit | 0.02 | 0.05 | 0.30 | 0.09 | 0.20 | 0.90 | 0.547 |
| *Adenium multiflorum* | Flower | 0.01 | 0.04 | 0.30 | 0.09 | 0.12 | 0.91 | 0.688 |
| *Cossinia pinnata* | Flower | 0.01 | 0.04 | 0.28 | 0.09 | 0.11 | 0.92 | 0.681 |
| *Dictyosperma album* | Flower | 0.01 | 0.03 | 0.36 | 0.19 | 0.12 | 0.94 | **0.021** |
| *Tournefortia arborescens* | Fruit | 0.01 | 0.05 | 0.27 | 0.14 | 0.02 | 0.95 | **0.013** |
| *Fernelia buxifolia* | Fruit | 0.01 | 0.03 | 0.34 | 0.09 | 0.27 | 0.96 | 0.997 |
| *Aloe macra* | Flower | 0.01 | 0.04 | 0.24 | 0.12 | 0.05 | 0.97 | 0.191 |
| *Leea guineensis* | Fruit | 0.01 | 0.04 | 0.25 | 0.09 | 0.12 | 0.98 | 0.852 |
| *Phyllanthus emblica* | Fruit | 0.01 | 0.03 | 0.31 | 0.16 | 0.12 | 0.99 | 0.472 |
| *Allamanda blanchetii* | Flower | 0.00 | 0.01 | 0.23 | 0.07 | 0.05 | 1.00 | 0.589 |
| *Pittosporum senacia* | Fruit | 0.00 | 0.01 | 0.14 | 0.00 | 0.07 | 1.00 | 0.999 |
| *Pandanus utilis* | Seed | 0.00 | 0.01 | 0.15 | 0.02 | 0.00 | 1.00 | **0.014** |

**Table S2** Generalized mixed model testing for a differential preference of food items between Phelsuma inexpectata and P. laticauda. The “food item” main effect represents food comsumption for P. inexpectata. Z tests were relative to zero for the main effects, while they are relative to the main effects for the interaction (testing for a difference beteen P. inexpectata and P. laticauda for each food item).

| Fixed effects | Estimate | Std. Error | z value | Pr(>\|z\|) | |
|---|---|---|---|---|---|
| food_itemMUS.sp._fruit | 0.73760 | 0.54391 | 1.356 | 0.175062 | |
| food_itemTOUARB_fruit | -2.54232 | 1.04480 | -2.433 | 0.014962 | * |
| food_itemALOMAC_fleur | -2.62657 | 1.04220 | -2.520 | 0.011728 | * |
| food_itemALLBLA_fleur | -2.76211 | 1.03662 | -2.665 | 0.007709 | ** |
| food_itemBEGSAL_fleur | -0.25812 | 0.47621 | -0.542 | 0.587808 | |
| food_itemCUPIGN_fleur | -1.71088 | 0.63110 | -2.711 | 0.006709 | ** |
| food_itemLEEGUI_fruit | -2.86888 | 1.03088 | -2.783 | 0.005387 | ** |
| food_itemCARPAP_fruit | 0.99834 | 0.52290 | 1.909 | 0.056233 | . |
| food_itemADEMUL_fleur | 0.03020 | 1.41768 | 0.021 | 0.983007 | |
| food_itemCOSPIN_fleur | 0.01667 | 1.00204 | 0.017 | 0.986724 | |
| food_itemPSICAT_fruit | 0.01411 | 1.00204 | 0.014 | 0.988762 | |
| food_itemPITSEN_fruit | -16.76283 | 2198.61299 | -0.008 | 0.993917 | |
| food_itemFERBUX_fruit | -2.32110 | 1.05082 | -2.209 | 0.027185 | * |
| food_itemHELFOE_fleur | 0.37925 | 0.64714 | 0.586 | 0.557842 | |
| food_itemALPPUR_fleur | -0.71753 | 0.70888 | -1.012 | 0.311446 | |
| food_itemSPOPUR_fruit | 0.66991 | 0.61402 | 1.091 | 0.275261 | |
| food_itemXANCHR_fleur | 1.45821 | 0.50044 | 2.914 | 0.003570 | ** |
| food_itemIPOPES_fleur | -0.60766 | 0.44098 | -1.378 | 0.168204 | |
| food_itemPHYEMB_fruit | -2.38147 | 0.74152 | -3.212 | 0.001320 | ** |
| food_itemPANSYL_fruit | -1.43959 | 0.42225 | -3.409 | 0.000651 | *** |
| food_itemCOCUVI_fruit | -2.06989 | 1.06242 | -1.948 | 0.051383 | . |
| food_itemPLURUB_fleur | 0.01395 | 0.63364 | 0.022 | 0.982439 | |
| food_itemDICALB_fleur | -0.83259 | 0.69132 | -1.204 | 0.228458 | |
| food_itemCITLIM_fruit | -0.77219 | 0.45924 | -1.681 | 0.092675 | . |
| food_itemGALGLA_fleur | 1.34765 | 0.42585 | 3.165 | 0.001553 | ** |
| food_itemSCATAC_fruit | -1.83855 | 0.54006 | -3.404 | 0.000663 | *** |
| food_itemPSIRET_fleur | 0.08671 | 0.29680 | 0.292 | 0.770175 | |
| food_itemPYRCOM_fleur | 0.17764 | 0.60687 | 0.293 | 0.769739 | |
| food_itemMANIND_fruit | 1.50747 | 0.78319 | 1.925 | 0.054257 | . |
| food_itemDICALB_fruit | -1.47080 | 0.49686 | -2.960 | 0.003074 | ** |
| food_itemDRAFLO_fruit | -0.62648 | 0.41365 | -1.515 | 0.129896 | |
| food_itemIXOCHI_fleur | -1.09174 | 0.47273 | -2.309 | 0.020920 | * |
| food_itemPandanus_utilis_seed | -16.34031 | 2045.43254 | -0.008 | 0.993626 | |
| food_itemgingembre.rouge | -17.26659 | 3276.24213 | -0.005 | 0.995795 | |
| food_itemQuiscales_indica | -15.82094 | 2690.44022 | -0.006 | 0.995308 | |
| food_itemMUS.sp._fruit:speciesPHELAT | 0.47726 | 0.96831 | 0.493 | 0.622095 | |
| food_itemTOUARB_fruit:speciesPHELAT | -15.53502 | 3112.59188 | -0.005 | 0.996018 | |
| food_itemALOMAC_fleur:speciesPHELAT | 1.33100 | 1.31439 | 1.013 | 0.311233 | |
| food_itemALLBLA_fleur:speciesPHELAT | 0.93036 | 1.49735 | 0.621 | 0.534376 | |
| food_itemBEGSAL_fleur:speciesPHELAT | -1.08964 | 0.63804 | -1.708 | 0.087675 | . |
| food_itemCUPIGN_fleur:speciesPHELAT | 0.25141 | 0.77736 | 0.323 | 0.746385 | |
| food_itemLEEGUI_fruit:speciesPHELAT | 0.86022 | 1.16064 | 0.741 | 0.458593 | |
| food_itemCARPAP_fruit:speciesPHELAT | 0.11020 | 0.64976 | 0.170 | 0.865328 | |
| food_itemADEMUL_fleur:speciesPHELAT | -1.15678 | 1.63676 | -0.707 | 0.479723 | |
| food_itemCOSPIN_fleur:speciesPHELAT | -1.28537 | 1.28409 | -1.001 | 0.316827 | |
| food_itemPSICAT_fruit:speciesPHELAT | 0.53106 | 1.18245 | 0.449 | 0.653347 | |
| food_itemPITSEN_fruit:speciesPHELAT | 14.55400 | 2198.61324 | 0.007 | 0.994718 | |
| food_itemFERBUX_fruit:speciesPHELAT | 0.33991 | 1.13813 | 0.299 | 0.765203 | |
| food_itemHELFOE_fleur:speciesPHELAT | -1.73481 | 0.73070 | -2.374 | 0.017588 | * |
| food_itemALPPUR_fleur:speciesPHELAT | -0.45216 | 0.78260 | -0.578 | 0.563421 | |
| food_itemSPOPUR_fruit:speciesPHELAT | 0.22426 | 0.67918 | 0.330 | 0.741259 | |
| food_itemXANCHR_fleur:speciesPHELAT | -0.11198 | 0.67947 | -0.165 | 0.869099 | |
| food_itemIPOPES_fleur:speciesPHELAT | -1.00242 | 0.70397 | -1.424 | 0.154461 | |
| food_itemPHYEMB_fruit:speciesPHELAT | 0.21725 | 0.96088 | 0.226 | 0.821126 | |

| | | | | | |
|---|---|---|---|---|---|
| food_itemPANSYL_fruit:speciesPHELAT | 0.59755 | 0.50433 | 1.185 | 0.236083 | |
| food_itemCOCUVI_fruit:speciesPHELAT | 3.06819 | 1.12559 | 2.726 | 0.006414 | ** |
| food_itemPLURUB_fleur:speciesPHELAT | -0.25567 | 0.72232 | -0.354 | 0.723370 | |
| food_itemDICALB_fleur:speciesPHELAT | -1.97418 | 1.00552 | -1.963 | 0.049607 | * |
| food_itemCITLIM_fruit:speciesPHELAT | -0.44101 | 0.59657 | -0.739 | 0.459764 | |
| food_itemGALGLA_fleur:speciesPHELAT | -1.87201 | 0.48824 | -3.834 | 0.000126 | *** |
| food_itemSCATAC_fruit:speciesPHELAT | -0.42670 | 0.67070 | -0.636 | 0.524641 | |
| food_itemPSIRET_fleur:speciesPHELAT | -0.83840 | 0.39833 | -2.105 | 0.035310 | * |
| food_itemPYRCOM_fleur:speciesPHELAT | -1.34849 | 0.71711 | -1.880 | 0.060045 | . |
| food_itemMANIND_fruit:speciesPHELAT | -0.01494 | 0.88851 | -0.017 | 0.986580 | |
| food_itemDICALB_fruit:speciesPHELAT | 1.31298 | 0.62531 | 2.100 | 0.035752 | * |
| food_itemDRAFLO_fruit:speciesPHELAT | -1.29836 | 0.67766 | -1.916 | 0.055373 | . |
| food_itemIXOCHI_fleur:speciesPHELAT | 0.05658 | 0.61258 | 0.092 | 0.926404 | |

Random effects:

| Groups | Name | Variance | Std.Dev. |
|---|---|---|---|
| gecko_id | (Intercept) | 1.663e-06 | 0.00129 |
| plateform_id | (Intercept) | 1.042e-02 | 0.10207 |

Number of obs: 1657, groups: gecko_id, 126; plateform_id, 29

**Table S3** Generalized mixed model testing for a differential preference of food item type (fruit versus flower) between Phelsuma inexpectata and P. laticauda. The intercept represents flower consumption for P. inexpectata.

| | Estimate | Std. Error | z value | Pr(>\|z\|) | |
|---|---|---|---|---|---|
| Intercept (P. inex, Flower) | -0.1883 | 0.1221 | -1.542 | 0.123 | |
| Type (P. inex, Fruit) | -0.7033 | 0.1785 | -3.940 | 8.15e-05 | *** |
| Species (P. lat, Flower) | -0.7328 | 0.1601 | -4.578 | 4.69e-06 | *** |
| Type:Species (P. lat, Fruit) | 1.0933 | 0.2208 | 4.953 | 7.32e-07 | *** |

Random effects:

| Groups | Name | Variance | Std.Dev. |
|---|---|---|---|
| gecko_id | (Intercept) | 4.549e-03 | 0.0674462 |
| plateform_id | (Intercept) | 3.277e-07 | 0.0005724 |

**Table S4** Generalized mixed model testing for a differential preference of food item origin (exotic versus native) between *Phelsuma inexpectata* and *P. laticauda*.

| | Estimate | Std. Error | z value | Pr(>\|z\|) | |
|---|---|---|---|---|---|
| Intercept (P. inex, Exotic) | -0.2144 | 0.1271 | -1.687 | 0.0917 | . |
| Status (P. inex, Native) | -0.7290 | 0.1824 | -3.997 | 6.41e-05 | *** |
| Species (P. lat, Exotic) | -0.0284 | 0.1559 | -0.182 | 0.8554 | |
| Status:Species (P. lat, Native) | -0.4305 | 0.2287 | -1.882 | 0.0598 | . |

Random effects:

| Groups | Name | Variance | Std.Dev. |
|---|---|---|---|
| gecko_id | (Intercept) | 0.01976 | 0.1406 |
| plateform_id | (Intercept) | 0.00000 | 0.0000 |

**Table S5** Model selection for the four GLMMs used to evaluate the effects of gecko species, plant status (native vs. exotic), and flower or fruit color on feeding events

| Model | Df | AIC | ΔAIC | BIC | ΔBIC | logLik |
|---|---|---|---|---|---|---|
| ~ species + statut + Color_flower + (1\| gecko_id) | 8 | 1990.6 | 0.00 | 1221.6 | 0.00 | -587.3 |
| ~ species × statut + Couleur_flower + (1\| gecko_id) | 9 | 1192.5 | 1.9 | 1227.4 | 5.8 | -587.3 |
| ~ species + statut + Color_fruit + (1\| gecko_id) | 8 | 1053.6 | 0.00 | 1090.5 | 0.00 | -516.8 |
| ~ species × statut + Color_fruit + (1\| gecko_id) | 9 | 1054.5 | 0.9 | 1095 | 4.5 | -516.2 |

**Table S6** Fixed-effect parameter estimates from the best GLMMs for flowers and fruits (reference levels: species = *P. inexpectata*, status = exotic, color = white). SE: standard error; z = z-value.

| **Predictor** | **Estimate** | **SE** | **z** | **p** |
|---|---|---|---|---|
| Intercept | 0.73 | 0.15 | 4.75 | <0.001 |
| Species (*P. laticauda*) | -0.16 | 0.09 | -1.66 | 0.098 |
| Status (Native) | 0.002 | 0.14 | 0.02 | 0.99 |
| Yellow flower | 0.37 | 0.15 | 2.41 | **0.02** |
| Pink flower | -0.11 | 0.19 | -0.56 | 0.58 |
| Red flower | -0.12 | 0.17 | -0.68 | 0.5 |
| Violet flower | 0.11 | 0.18 | 0.63 | 0.53 |
| Random effect variance = 0.06 | | | | |
| Intercept | 0.986 | 0.185 | 5.318 | <0.001 |
| Species (*P. laticauda*) | 0.141 | 0.108 | 1.303 | 0.193 |
| Status (Native) | -0.49 | 0.14 | -3.61 | **<0.001** |
| Dark fruit | -0.11 | 0.15 | -0.72 | 0.47 |
| Yellow fruit | -0.64 | 0.22 | -2.97 | **0.003** |
| Orange fruit | 0.07 | 0.18 | 0.39 | 0.69 |
| Red fruit | -0.33 | 0.2 | -1.65 | 0.09 |
| Green fruit | 0.23 | 0.17 | 1.38 | 0.17 |
| Random effect variance = 0.074 | | | | |

**Table S7** Post-hoc pairwise comparisons for colour preferences, calculated using the package *emmeans*. LCL: lower confidence limit; UCL: upper confidence limit

| | **Color/ Status** | **emmean** | **SE** | **asymp.LCL** | **asymp.UCL** |
|---|---|---|---|---|---|
| Fruit | White | 0.81 | 0.13 | 0.56 | 1.07 |
| | Dark | 0.71 | 0.10 | 0.51 | 0.90 |
| | Yellow | 0.17 | 0.15 | -0.13 | 0.48 |
| | Orange | 0.88 | 0.10 | 0.69 | 1.07 |
| | Red | 0.49 | 0.16 | 0.17 | 0.80 |
| | Green | 0.93 | 0.19 | 0.56 | 1.31 |
| Flower | Green | 1.04 | 0.15 | 0.75 | 1.34 |
| | Whte | 0.65 | 0.08 | 0.49 | 0.82 |
| | Yellow | 1.02 | 0.10 | 0.82 | 1.23 |
| | Pink | 0.55 | 0.16 | 0.24 | 0.86 |
| | Red | 0.54 | 0.14 | 0.26 | 0.81 |
| | Violet | 0.77 | 0.19 | 0.39 | 1.14 |
| | Exotic | 0.96 | 0.10 | 0.79 | 1 |
| | Native | 0.48 | 0.09 | 0.31 | 0.65 |

**Table S8** Individual specialization values for the two datasets. P-values are reported for WIC/TNW and PSi.

| | **5 items** | | **3 items** | |
| --- | --- | --- | --- | --- |
| | **Pheine** | **Phelat** | **Pheine** | **Phelat** |
| **WIC** | 0.011 | 0.011 | 0.01 | 0.01 |
| **BIC** | 0.015 | 0.013 | 0.03 | 0.02 |
| **TNW** | 0.026 | 0.024 | 0.04 | 0.03 |
| **WIC/TNW** | 0.43; 0.001 | 0.47; 0.001 | 0.24; 0.001 | 0.37; 0.001 |
| **PSi** | 0.28; 1 | 0.30; 1 | 0.25; 1 | 0.26; 1 |
